# Magnesium and Multivalent metals drive chaperone failure

**DOI:** 10.64898/2026.12.12.773520

**Authors:** Jordan Aposhian, Zachariah Gabani, Tyler Ball, Caleb Olson, Ainsley Bartz, Ryan Smith, Harper Bealke, Noah Dubois, Amanda Hargraves, Natalie Staelgraeve, Claire Swiecki, Todd Wells, Daniel Paredes, Scott Horowitz

**Affiliations:** Department of Chemistry & Biochemistry, University of Denver, Denver, CO, 80210, USA; Knoebel Institute for Healthy Aging, University of Denver, Denver, CO, 80210, USA

**Author notes:** Correspondence to be addressed Scott Horowitz, Todd Wells, and Daniel Paredes. contributed equally (Zachariah Gabani, Tyler Ball).

## Abstract

Molecular chaperones prevent protein aggregation (holdase activity). Chaperone failure is associated with multiple neurodegenerative diseases, such as Parkinson’s Disease, in which magnesium imbalance has been suggested as an important factor. Here we show that magnesium and multivalent metals are generally highly inhibitory to chaperone holdase activity according to their polarizability. At physiological concentrations, magnesium switches chaperones into protein aggregators *in vitro*. While magnesium does not affect α-synuclein aggregation *in vitro*, its aggregation increases with magnesium concentration in cells. These observations suggest a role for metals in proteostasis failure.

## Introduction

Ensuring healthy protein folding homeostasis (proteostasis) is vital to cellular function, with many diseases associated with proteostasis failures. (*1*) In particular, protein chaperones are molecules that aid in protein folding (foldase activity) or prevent partially or misfolded protein intermediates from aggregating (holdase activity). Vital holdase activity has been demonstrated for many important chaperones, including both chaperones that also have only holdase activity as well as those with foldase activity. (*1*) It is now well understood that many chaperones that display primarily holdase activity are highly important to maintaining proteostasis. (*1*)

However, our understanding of holdase activity in the cell is still poor. In the mid 1990s, two studies found that the holdase activity of two chaperone proteins, Hsp90 and disulfide isomerase, are massively reduced by the presence of physiological concentrations of free divalent salts, especially magnesium. (*2, 3*) Perhaps as a result of these studies, published *in vitro* assay conditions to measure holdase activity largely omit any divalent cations, presumably to create assay conditions in which the holdase activity is maximal. This omission leaves a large hole in our understanding of proteostasis: if cellular conditions typically have ∼1 mM Mg^2+^ free and an additional ∼50 mM Mg^2+^ bound (*4*), how do chaperones continue to function in this environment if the physiological level of free Mg^2+^ is highly inhibitory? Moreover, what implications does this level of Mg^2+^ have in cases where the chaperoning system is challenged, such as neurodegenerative disease?

In this study, we report that the inhibitory effects of multivalent cations are general across chaperones, chaperone clients, and extend to physiological conditions. Moreover, physiological free concentrations of Mg^2+^ are sufficient to turn chaperones into protein aggregators. We find that this activity arises from the Misono softness of the metal. We then test the effects of divalent cations in cells and find that magnesium levels dictate the ability for the cell to suppress pathological protein aggregation of a test case, α-synuclein.

## Results

### Magnesium Inhibits Holdase Activity

To analyze the effect of divalent metals on chaperones, we used a model aggregation system consisting of a client aggregating protein, luciferase, and a potent molecular chaperone, G-Quadruplex Seq576 (*5*–*10*) (Figure 1A). When heated, Seq576 prevented protein aggregation, and thus the luciferase remained soluble (Figure 1B.i). Heating luciferase alone above its melting temperature caused all luciferase to aggregate and pellet when centrifuged, with none remaining in the soluble fraction (Figure 1B.iii.). As magnesium chloride was added to the luciferase in the presence of the chaperone, proportionally larger fractions of luciferase aggregated (Figure 1B.ii). Complete holdase activity inhibition was observed well below physiological free Mg^2+^ concentrations. Based on these observations and similar observations from previous studies with other chaperones (*2, 3*), we hypothesized that Mg^2+^ decreased the holdase activity. To determine whether this was the case, and if it was specific to Mg^2+^, we needed to test a wide variety of other explanations.

**Figure 1.**
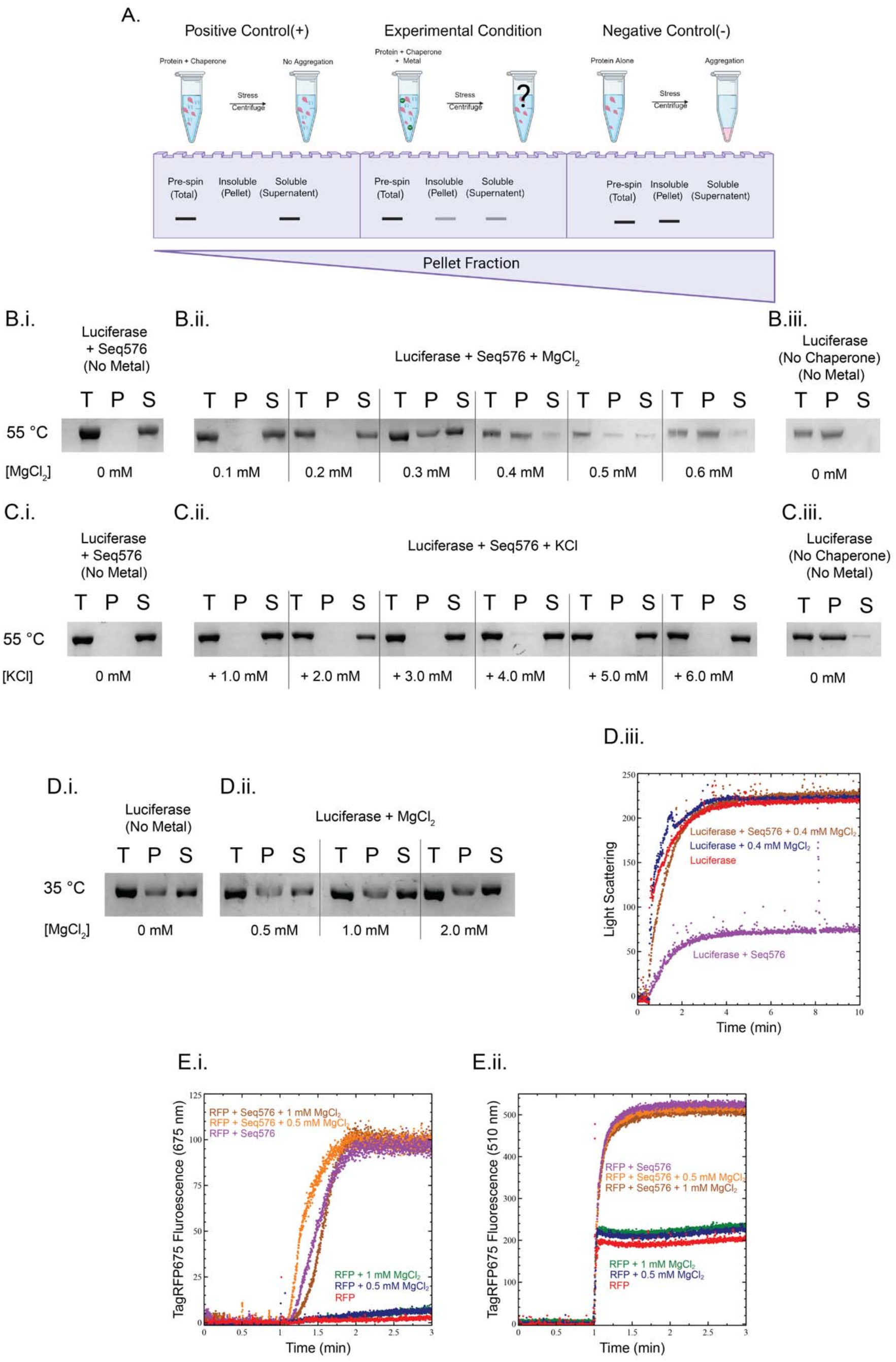
Mg^2+^ inhibits holdase activity. (A) Schematic of the experimental design of spin-down assay, gel controls, and outputs. (B) Spin-Down Assay at 55 °C with 3.2 μM luciferase in 1 mM potassium chloride, 10 mM Tris-HCl (pH 7.5) with added i). 32 μM Seq576 ii). 32 μM Seq576 and noted concentrations of magnesium chloride iii). or without any other components. (C). Same as B but with noted potassium chloride instead of magnesium chloride (D) A Spin-Down Assay at 35 °C with 3.2 μM Luciferase in 1 mM potassium chloride, 10 mM Tris-HCl (pH 7.5) where increasing amounts of magnesium chloride are added iii) A light scattering assay at 41 °C with 140 nM luciferase in 50 mM potassium chloride, 40 mM MOPS (pH 7.5) in the presence or absence of 400 μM magnesium chloride and or 1.4 μM Seq576. (E) A kinetic fluorescence experiment with 0.5 μM TagRFP675 in the presence or absence of 1 μM Seq576 i). 0.5 mM or 1mM magnesium chloride at 598/675 nm excitation/emission ii). 388/510 nm. All triplicates of data can be found in the supplement; reference Table A1.

To test whether the inhibitory effects of Mg^2+^ upon holdase activity were due to ionic strength, we substituted magnesium chloride in the assay for potassium chloride at higher concentrations. As potassium chloride was added in considerably higher concentrations, no changes were seen in the holdase activity of Seq576 (Figure 1C), dissimilar to the Mg^2+^. These results eliminate two possible explanations for the inhibitory effects of the magnesium chloride: the chloride ion is not the acting agent, nor is this inhibitory effect simple ionic screening.

Mg^2+^ also does not change the secondary structure of Seq576 (figure S1) and does not change its self-oligomerization (figure S2). The holdase inhibition activity of magnesium is also not buffer-dependent; when in potassium phosphate instead of Tris, the effect is still present (figure S3). This test provides additional evidence that the effect is not anion-mediated as phosphate is in great excess compared to Mg^2+^. The effect of Mg^2+^ is also not caused by a change in pH as the concentrations of Mg^2+^ added to the buffer system did not appreciably change the pH.

In heat denaturation, the protein unfolds in the presence of the chaperone and aggregation can therefore be inhibited by binding the native state. To determine whether this effect depends on the starting state of the protein, we also performed a spin-down holdase assay with chemically denatured luciferase that starts the assay unfolded. Like the heat denaturation, Seq576’s holdase activity was inhibited by the Mg^2+^ (figure S4, S5). Protein starting state therefore does not impact magnesium’s ability to reduce Seq576’s holdase activity.

Some metals are known to increase protein fibril formation, (*11*) and so we tested whether effects of magnesium directly upon aggregation could account for the apparent chaperone inhibition. To do so, we lowered the temperature without including a chaperone such that without chaperone only about 50% of the luciferase aggregated into the pellet fraction, and 50% remained soluble (Figure 1D.i). Increasing the Mg^2+^, the amount of protein visible in the soluble fraction remained the same (Figure 3D.ii), showing that the Mg^2+^ was not causing greater protein aggregation on its own. We validated this observation via light scattering, which reports on relative particle size and population. Luciferase with Mg^2+^added did not cause greater light scattering or increased speed of aggregation than luciferase alone (Figure D.iii). Mg^2+^ thus did not cause greater client aggregation, but instead inhibits the holdase activity of Seq576.

### Mg^2+^ does not disable foldase activity

The inhibitory effects of Mg^2+^ upon the holdase activity are powerful, but prompted the question: would Mg^2+^ similarly inactivate the chaperone’s ability to directly aid protein folding (foldase activity)? To test this possibility, we employed a fluorescence-based refolding assay using TagRFP675. (*5, 9*) TagRFP675 was denatured chemically in guanidinium chloride before being diluted into buffer to allow TagRFP675 to refold in the presence or absence of a chaperone. TagRFP675 alone did not refold appreciably in solution on its own and this was unaffected by the addition of Mg^2+^ (0.5-1 mM Figure 1E.i, figure S7). Nor was the protein refolding to the intermediate state affected by Mg^2+^ without chaperone (Figure 1E.ii, figure S8). However, when Seq576 was added to chaperone, TagRFP675’s fluorescence signal increased considerably in all Mg^2+^ conditions (Figure 1E.i-iii), showing refolding similar to the absence of Mg^2+^. These data show that Seq576 in the presence of Mg^2+^ still assists TagRFP675 in folding, unlike its holdase activity that has been deactivated. These data indicates that the chaperone is still able to interact with TagRFP675 to aid its folding in the presence of Mg^2+^. These data therefore suggests that the Mg^2+^ and Seq576 are not in complete direct binding competition, and that the other explanations are required.

### Magnesium’s holdase inhibition is broad across many systems

How general is this inhibitory effect of Mg^2+^ upon holdases (Figure 2A)? The two previous cases in the literature plus Seq576 would suggest generality among holdases, but we tested two more chaperone systems, one nucleic acid-based and one protein based.

**Figure 2.**
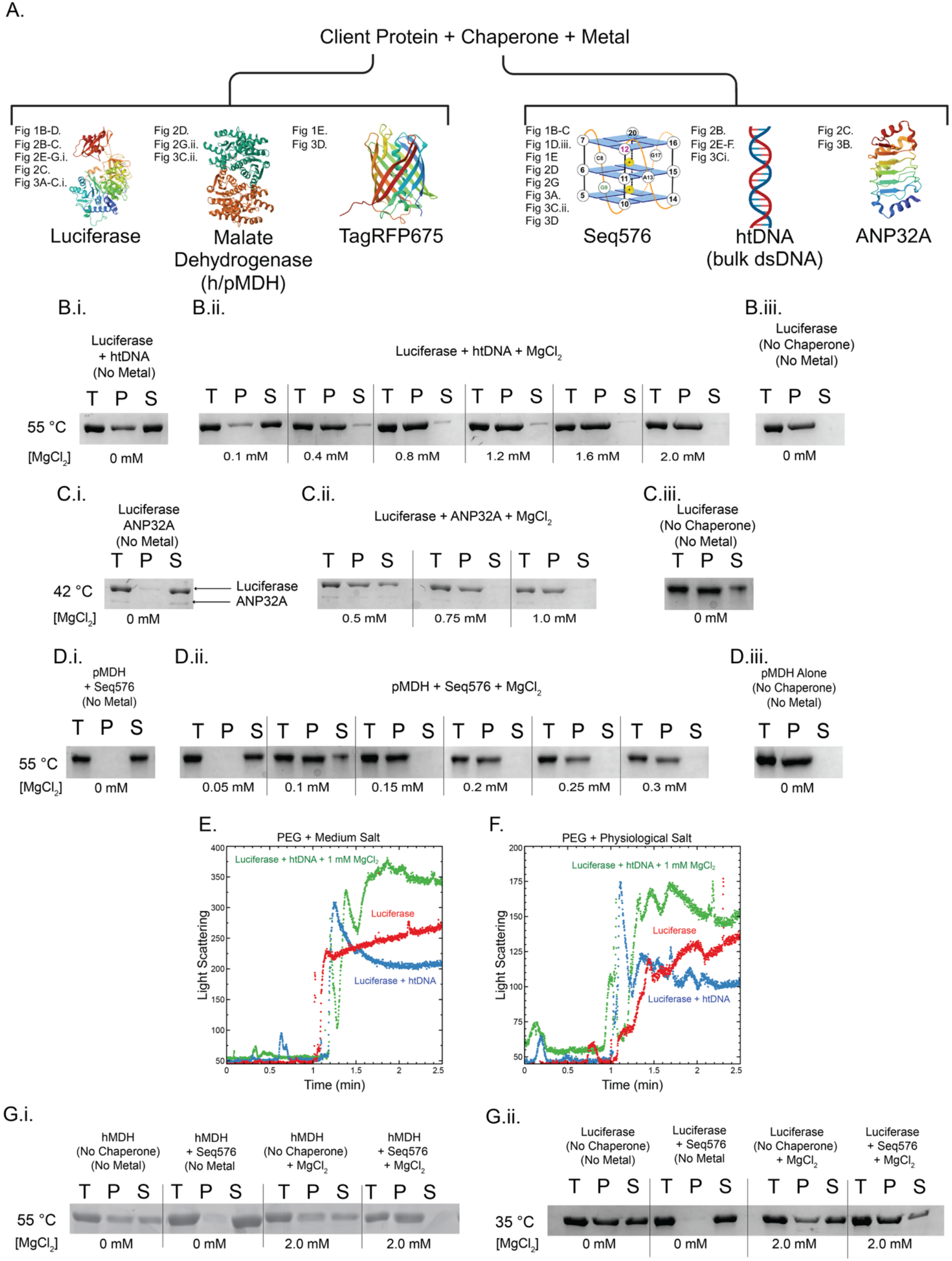
Magnesium chloride broadly affects multiple chaperones and clients. A) Schematic showing the different client proteins (Luciferase pdb-1LCI, human/porcine MDH pdb-7RM9, and TagRFP675 pdb-4KGF and chaperones (Seq576, htDNA, ANP32A pdb-2JE1) used throughout the paper, with a reference to find which experiments they are used in. (B) Spin-Down Assay at 55 °C with 3.2 μM luciferase in 1 mM potassium chloride, 10 mM Tris-HCl (pH 7.5) with added i). 32 μM per base htDNA ii). 32 μM per base htDNA and noted concentrations of magnesium chloride iii). or, without any other components. (C) Same as B with 0.8 μM ANP32A instead of htdNA (D) Same as B with 3.2 μM pMDH instead of luciferase and 32 μM Seq576 instead of htDNA (E) Light scattering with 146 nM luciferase in 200 g/L PEG4000 and 40 mM MOPS, 50 mM potassium chloride and with or without 50 μM Seq576 and or 1 mM magnesium chloride. (F) Same as E with 120 mM potassium chloride and 5 mM NaCl. Absolute differences in y axis are not being compared between E and F, patterning of traces within each figure are being compared. All triplicates of data can be found in the supplement; reference Table S1. (G) i) Spin-Down Assay i) at 55 °C with 3.2 μM MDH or ii) at 35 °C with 3.2 μM luciferase in 1 mM potassium chloride, 10 mM Tris-HCl (pH 7.5) with either or 32 μM Seq576 and 2.0 mM magnesium chloride. All triplicates of data can be found in the supplement; reference Table A1.

**Figure 3.**
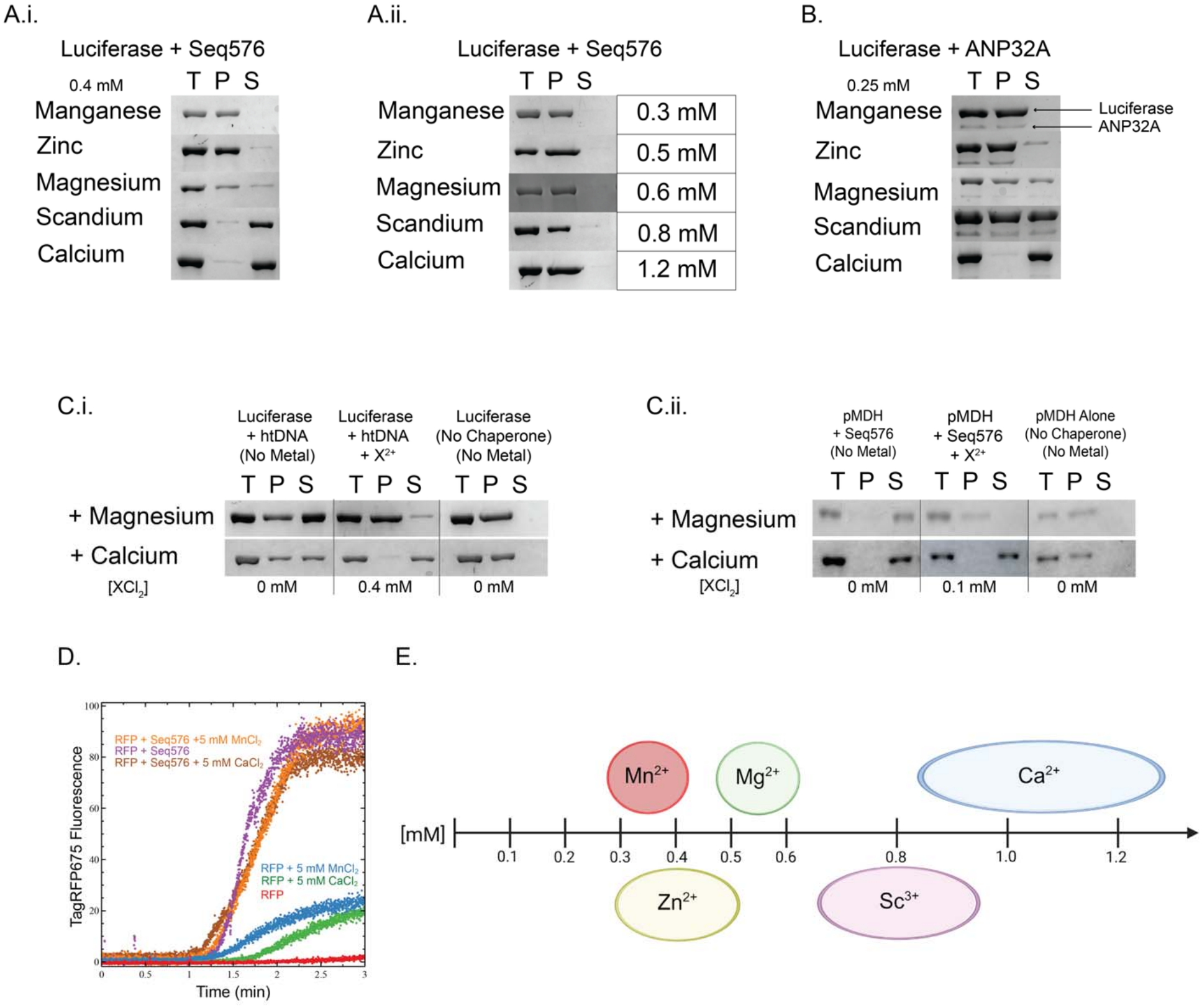
Multivalent metals inhibit holdase activity at different strengths based on their Misono softness, and can turn chaperones into aggregators. (A) Spin-down assay with 1 mM potassium chloride, 10 mM Tris-HCl (pH 7.5) where i) 3.2 μM luciferase is aggregated at 55 °C with or without 32 μM Seq576 and 0.4 mM manganese chloride, zinc chloride, magnesium chloride, scandium chloride, or calcium chloride. ii) various higher levels of the metals found in “i.” (B) Spin-down assay with 1 mM potassium chloride, 10 mM Tris-HCl (pH 7.5) where 3.2 μM luciferase is aggregated at 42 °C with or without 0.8 mM ANP32A and 0.25 μM manganese chloride, zinc chloride, magnesium chloride, scandium chloride, or calcium chloride. (C) Spin-Down Assay at 55 °C with in 1 mM potassium chloride, 10 mM Tris-HCl (pH 7.5) with i) 3.2 μM luciferase, 32 μM by base htDNA, and 0.4 mM magnesium chloride or calcium chloride. ii) 3.2 μM MDH, 32 μM Seq576, and 0.1 mM magnesium chloride or calcium chloride. (D) A kinetic fluorescence experiment with 0.5 μM TagRFP675 in the presence or absence of 1 μM Seq576 and/or 5 mM magnesium chloride at 598/675 nm excitation/emission. (E) A schematic showing the average range in a spin-down assay from B.ii. All triplicates of data can be found in the supplement; reference Table A1.

Bulk duplex herring testes DNA (htDNA) possesses weak holdase activity. (*12, 13*) When using luciferase as the client protein, htDNA prevented most of the luciferase aggregation (Figure 2B.i). Incubating htDNA with higher Mg^2+^, its holdase activity decreased proportionally (Figure 2B.ii).

The holdase protein ANP32A (*14*) showed the same effects (Figure 2C). Substituting Mg^2+^ for K^+^, the chaperones activities do not change (figure S9, S10), similar to Seq576, showing it is also not an ionic strength effect for these chaperones. Combined with the two previous cases in the literature, these results indicate that the holdase inhibition of Mg^2+^ is broad across many chaperones.

To test client specificity, we additionally performed aggregation experiments using two different forms of Malate Dehydrogenase (MDH) as the client. Porcine MDH is kept from fully aggregating in the pellet fraction by Seq576 (Figure 2D.i.). When incubated with Mg^2+^, Seq576’s ability to chaperone MDH reduces proportionally to the amount of Mg^2+^ (Figure 2D.ii). When Mg^2+^ is substituted for equivalent ionic strength of K^+^, the chaperone works fully (figure S11). Similar effects are seen with human MDH (hMDH) (Fig 2G.i.).

Using light scattering, the effects of Mg^2+^ persist into physiological crowding conditions using PEG, and the combination of crowding with PEG and physiological salt levels (Figs 2E, F). At physiological conditions, the effects of Mg^2+^ were weakened slightly, but were still apparent. Together, these data showed that the inhibitory effects of Mg^2+^ upon holdase activity were general.

### Magnesium Turns Chaperone into an Aggregator

At lower temperature, where the hMDH is about 50% aggregated on its own, the Seq576’s holdase activity was not just inhibited. Instead the chaperone caused the hMDH to aggregate more than hMDH on its own (Figure 2G.i). This switch was also observed when repeated with luciferase under conditions where it only partially aggregates on its own (Figure 2G.ii.). This aggregator behavior can also be seen with htDNA as the chaperone (Figure 2B.ii), where the chaperone causes greater aggregation at higher Mg^2+^ concentrations. These results show that the addition of Mg^2+^ is sufficient to turn the chaperone into an aggregator for at least these two clients and two chaperones.

### Divalent Metals Reduce Chaperone Activity at Different Strengths

What about Mg^2+^ is causing the holdase inhibition? Could it be a specific metallic property? As we had determined that it was not due to: client, client starting state, chaperone specificity, metal-induced aggregation of the protein itself, ionic screening, overtly affecting binding, nor anion, we hypothesized the explanation lay in a specific metallic property. To gain insight into what might be causing magnesium’s holdase inhibition, we tested if it was an effect specific to Mg^2+^ or if other multivalent cations acted similarly. We compared Mg^2+^ to Ca^2+^, Zn^2+^, and Mn^2+^ as biologically relevant divalent metals, as well as Sc^3+^, as a trivalent example.

When compared at the same metal concentration of 0.4 mM, the metals showed a variety of different inhibition levels. Mn^2+^ fully inhibited the holdase activity, Mg^2+^ and Zn^2+^ showed nearly full inhibition, while Sc^3+^ and Ca^2+^ showed no discernible inhibition

(Figure 3A.i). Comparing the average concentrations at which each metal fully inhibited the holdase activity showed the same trends, with Mn^2+^ and Zn^2+^ showing the strongest effects and Ca^2+^ the weakest (Fig 3A.ii) over a concentration range from 0.3 for Mn^2+^ to 1.2 mM for Ca^2+^.

Is this metallic trend chaperone or client specific? To test chaperone specificity, we repeated all of these metals with the chaperone protein ANP32A and observed the same ordering of metal inhibition activity (Figure 3B). Repeating two metals of different activity (Mg^2+^ and Ca^2+^) with htDNA as the chaperone again showed the same trends (Figure 3C.i.). Using MDH as the client instead of luciferase also showed the same trends (Figure 3C ii.). Like Mg^2+^ (Figure 1E), neither Mn^2+^ nor Ca^2+^ lessened the ability for the chaperone to refold TagRFP675 *in vitro* (Figure 3D, S12), still showing holdase activity inhibition without inhibiting foldase activity. Therefore, the metal dependence of the holdase inhibition is general and in the order: Mn^2+^>>Zn^2+^>Mg^2+^>Sc^3+^>>Ca^2+^ (Figure 3E).

Many metallic trends have been previously observed in the literature, and so we compared the trend observed here with known metallic trends to gain greater insight into the atomistic driving force of the inhibition. Briefly, this trend did not match many well-studied metallic trends including: the Hoffmeister series, the Irving-Williams series, atomic radius, ionic radius, charge density, hydration radius, nor the energy to remove a water from the metal hydration shell. However, this order of metals does correctly match the Misono softness parameter of the metals (*15*), which describes metal polarizability. As a result, we conclude that the multivalent metal polarizability, as in the formulation proposed by Misono (table S1) dictates the inhibitory action of multivalent metals upon holdases.

### Mg^2+^ causes greater aggregation in cells

Do these holdase inhibition effects of divalent metals affect protein aggregation in the cell? Recent literature pointing to the importance of Mg^2+^ in Parkinson’s Disease suggested examining this possibility for α-synuclein aggregation. (*16*) We tested the effects of two metals with differing activity, Mg^2+^ and Ca^2+^, on the aggregation of α-synuclein in HEKA53T-YFP cells (Figure 4A). *In vitro* fibril formation of α-synuclein on its own was not affected by increased Mg^2+^ via ThT fluorescence (Figure 4B). (*17, 18*) Cells were plated in DMEM buffer, then treated a day later with preformed α-synuclein fibrils, and then a day later with one of three salt conditions, 2 mM magnesium sulfate, 2 mM calcium chloride, or 8 mM potassium chloride as an equivalent monovalent ionic strength control. α-synuclein was then visualized over two days for changes in aggregation (Figure 4A). While the Ca^2+^ and K^+^ showed no significant increase in α-synuclein aggregation over control, the Mg^2+^ supplement caused a substantial increase in α-synuclein aggregation (Figure 4C,D). As the *in vitro* fibril formation by α-synuclein was unaffected by Mg^2+^, the increased α-synuclein aggregation in cells likely arises not from the Mg^2+^ affecting the intrinsic aggregation of the protein itself, but instead from the effects of Mg^2+^ upon factors that modify or suppress its aggregation.

**Figure 4.**
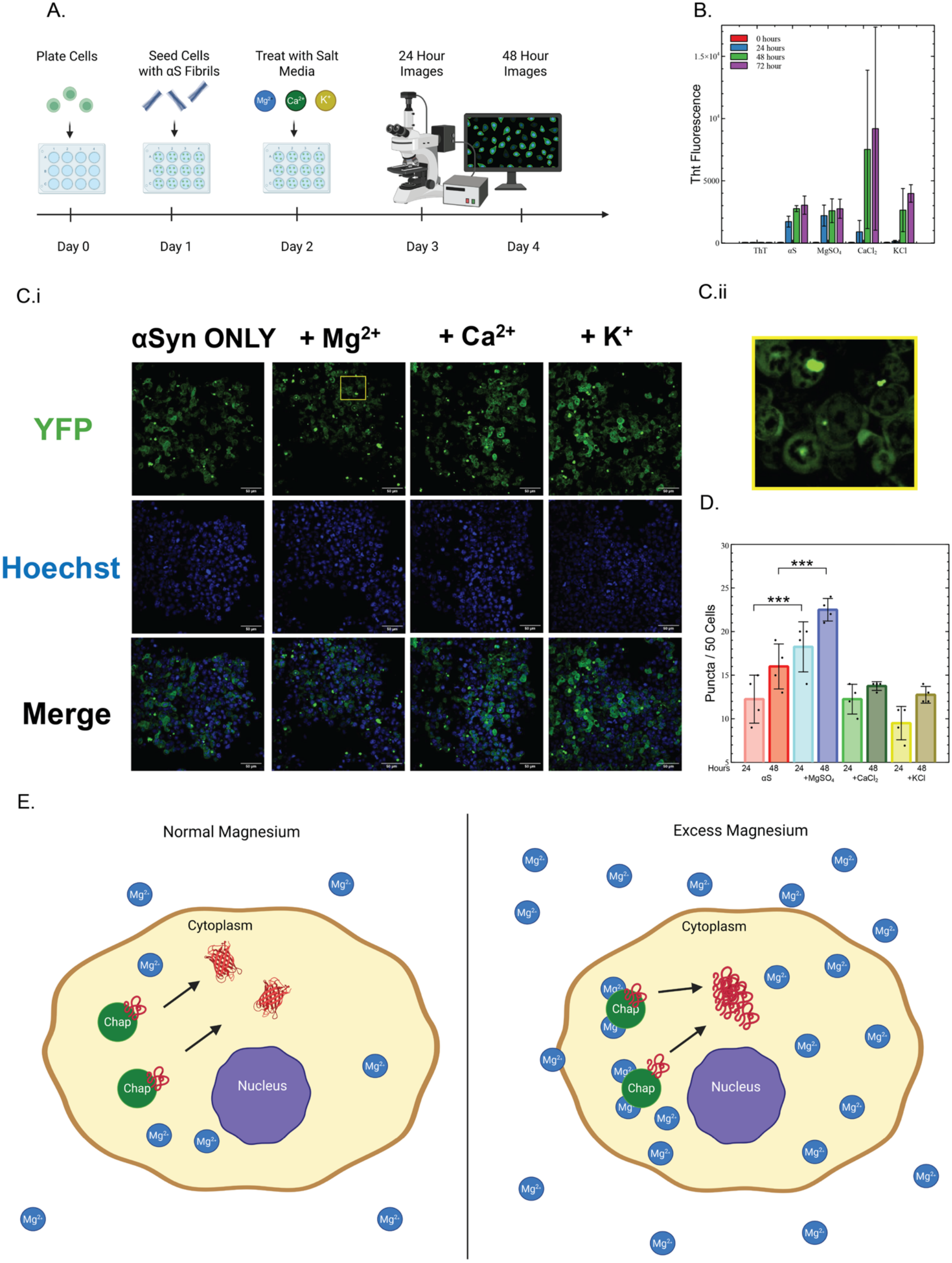
Unlike *in vitro*, αS aggregates more in cells in the presence of elevated Mg^2+^ than Ca^2+^. A) Schematic showing the timeline of how HEK cells were treated. (B) *In vitro* ThT fluorescence assay of 70 μM αS with 2 mM magnesium sulfate, 2 mM calcium chloride, or 8 mM potassium chloride. (C) Confocal imaging of HEK cells expressing mutant αS-YFP, which were seeded with αS PFFs with the YFP (green), Hoechst (blue), or merged channels, treated with media (DMEM which includes 1.79 mM calcium chloride, 0.0004 mM ferric nitrate, 0.81 mM magnesium sulfate, 5.3 mM potassium chloride, 44 mM sodium bicarbonate, 110 mM sodium chloride and 0.9 mM sodium phosphate monobasic) supplemented with additional 2 mM magnesium sulfate, 2 mM calcium chloride, or 8 mM potassium chloride. Images were taken 48 hours after supplemental media. D) Quantification of puncta per 50 cells from B. ***Two-way ANOVA p<0.0001, n=4 biological replicates (E) Schematic showing divalent metals turning chaperones into aggregators.

## Discussion

Here, we investigated the effects of multivalent metals, especially Mg^2+^, upon the holdase activity of chaperones. Multivalent metals are specifically inhibitory to the holdase activity, and at least in some cases, are sufficient to convert the chaperone into a protein aggregator. The effects are metal-dependent, corresponding to the Misono softness of the metal. Finally, while Mg^2+^ does not affect the aggregation of α-synuclein on its own, it does cause an increase in α-synuclein aggregation in the cell.

The Hard and Soft Acids and Bases (HSAB) theory, introduced by Pearson, provides a framework for understanding acid-base interactions based on the electronic properties of the interacting species. (*19, 20*) Hard acids and bases are characterized by high charge density, low polarizability, and compact electron distributions, whereas soft acids and bases possess low charge density, high polarizability, and diffuse electron clouds that are readily distorted. (*19, 20*) Consequently, hard species preferentially interact with hard species and soft species with soft species. Pearson originally treated hardness and softness as qualitative descriptors of reactivity, defining softness as the inverse of hardness. (*19*) Hard species resist deformation of their electron density, whereas soft species readily undergo charge redistribution during chemical interactions. Although this framework successfully explains many trends in coordination chemistry and ligand selectivity, it does not provide a direct quantitative measure of hardness or softness. Misono extended the HSAB concept by introducing a quantitative softness parameter derived from experimentally measurable electronic properties, principally the ionization potential and electron affinity. (*15*) In this treatment, softness reflects the susceptibility of a species to electronic reorganization and is closely related to polarizability, frontier orbital behavior, and ultimately the extent of interaction with the surrounding solvent environment. By transforming softness from a qualitative concept into a measurable physicochemical parameter, Misono provided a more rigorous basis for correlating electronic structure, hydration behavior, and metal-ligand interactions. (*15*)

There still remains the question as to why the Misono softness of the metal environment changes the ability for a chaperone to prevent aggregation? We thus far consider two hypotheses that are consistent with all of the data here, and could occur either separately or in combination. In the first, the binding of metals to the chaperone modifies the binding site available to the aggregating protein – not in competitive inhibition – but in a manner that changes the presentation of aggregation-prone regions that could increase aggregation. In the second hypothesis, the metal binding to the chaperone causes a change in the ordering of the water near the chaperone surface that modifies the relative entropic favorability of aggregation with the chaperone, essentially modifying the hydrophobic effect.

In Parkinson’s disease, the link to disturbed Mg^2+^ homeostasis is now supported by converging epidemiologic, genetic, and experimental evidence, even though the direction of the measurable Mg^2+^ abnormality depends on the compartment being studied. Peripheral biomarker studies remain inconsistent: a meta-analysis of case-control studies reported higher circulating Mg in serum, blood, and possibly CSF in PD, but also emphasized that most total body Mg is intracellular and that peripheral measurements cannot by themselves resolve neuronal Mg status. (*21*)

Mechanistically, prior work has mostly framed Mg^2+^ as a modulator of α-synuclein assembly and of neuronal stress responses, but without a clear explanation for how altered Mg^2+^ homeostasis becomes coupled to proteostasis failure in cells. (*18, 22, 23*) Against this background, the present work offers a plausible mechanistic bridge: mildly elevated Mg^2+^ inhibits chaperone holdase activity, can convert holdases into aggregation-promoting factors *in vitro*, and increases α-synuclein aggregation in cells even when direct effects on purified α-synuclein are limited. Thus, leading to the proposed hypothesis that the pathological importance of Mg^2+^ in PD could partially arise in part from suppression of the proteostatic systems that normally buffer α-synuclein aggregation.

On a broader scale, the work here brings into question the evolutionary driving factors that led to the concentrations of Mg^2+^ that occur naturally in cells. It is possible that ∼1 mM free Mg^2+^ is an evolutionary compromise that both allows Mg^2+^ to be used in its many structural and co-factor capacities, while also keeping the concentration just low enough that in otherwise healthy conditions, holdase functions are still able to function. In RNA contexts, chelated Mg^2+^ can also play a role similar to when unchelated, (*4*) raising the possibility of even higher relevant Mg^2+^ levels to holdase activity.

Finally, due to the large number of variables in this line of investigation, this work introduces a new curated undergraduate research experience (CURE) studying the effects of metals upon chaperone activity using hMDH (table S1, table S2). In the work here, the chaperone-to-aggregator switch by Mg^2+^ was discovered by the students in the biochemistry CURE class, and many future investigations into this activity are appropriate for a CURE. This new CURE provides both the ability for undergraduates to have the opportunity to participate in impactful science without large monetary investment, as well as to further our understanding of the roles of metals in biology.

## Acknowledgements

We would like to thank Joseph D. Yesselman for initial consultation and financial contribution that led to this project, and Mark C. Diamond for the cell line. We would like to acknowledge funding from NIH R35GM142442.

## Data availability

Upon acceptance, data will be deposited in a public repository for complete accessibility.

## CRediT

Conceptualization by S.H. Verification by A.B, R.S., H.B., N.D.,A.H. N.S., C.S., J.A., Z.G. Investigation by (A.B, R.S., H.B., N.D., A.H. N.S., C.S., J.A., Z.G.. Writing - Original Draft: J.A. and S.H. Writing - Review and Editing: J.A., S.H., T.W., D.P., Z.C., T.B., C.O. Visualization: J.A., Z.G., T.B. Supervision: S.H., T.W, D.P. Project administration: S.H., T.W., D.P. Funding acquisition: S.H., D.P.

