## supplemental figures and methods for "Magnesium and Multivalent metals drive chaperone failure"

#### Plasmid Construction

Synthetic genes encoding human MDH1 (hMDH) were prepared by Biomatik (Ontario, Canada) and delivered pre cloned into the pET-28 expression vector. The 6,288-bp expression plasmid carried a kanamycin resistance gene and a T7 promoter with a lac operator. The open reading frame encoded a 20-residue N-terminal extension followed by residues 2–334 of human cytosolic malate dehydrogenase (MDH1, UniProt P40925). At the C terminus, a Leu–Glu linker joined human hMDH to a hexahistidine ($His_6$) tag.

#### hMDH purification

Chemically competent *Escherichia coli* BL21(DE3) cells (25 µL) were mixed with 2.5 µL of the hMDH plasmid (100 ng/µL) and incubated on ice for 30 min. Cells were heat shocked at 42 °C for 45 s, returned to ice for 2 min, and allowed to incubate in LB for 1 h at 37 °C. 100 µL of the incubated cells were plated on prewarmed agar plates.

A single colony was selected from the plate and was used to inoculate a starter culture of LB supplemented with kanamycin 20 µg/mL. Starter cultures were then incubated at 37 °C/200 rpm 17 h. A 15-mL aliquot of starter culture was used to inoculate 1.5 L of LB supplemented with kanamycin. Cultures were then incubated at 37 °C/200 rpm until the $OD_{600}$ reached 0.6–1.0. hMDH expression was then induced with isopropyl β-D-1-thiogalactopyranoside (IPTG), and incubation continued for 19 h at 19 °C/200rpm. Cells were harvested by centrifugation, and each pellet was resuspended in 25 mL of buffer containing 50 mM Sodium Phosphate 300mM sodium chloride and 10 mM imidazole.

The resuspended cells were lysed by sonication on ice, and the lysate was centrifuged for 30 min 4 °C to remove insoluble material. The clarified lysate was loaded onto a equilibrated nickel-affinity column. Bound $His_6$-tagged hMDH was eluted using a buffer containing 50 mM sodium phosphate, 300mM sodium chloride and 250 mM imidazole. Elution fractions were analyzed by SDS–PAGE with Coomassie staining, and fractions containing pure hMDH were pooled.

Pure pooled fractions of hMDH were then placed in Spectra/Por dialysis tubing (6000–8000 Da MWCO) and exchanged three times 3 h each against 10 mM Tris Buffer, pH 7.4, 1 mM KCl. Final protein was aliquoted at 0.5 mL and flash frozen in liquid nitrogen and finally stored at −80 °C until use.

#### Thermal Aggregation Spin Down Assay

3.2 µM Luciferase (Promega, E170A), malate dehydrogenase (pMDH) (porcine-heart, Sigma-Aldrich), or hMDH were dissolved in 10 mM sodium phosphate buffer with 0.8 µM ANP32A (Sino Biological), 32 µM Seq576 (IDT), or 32 µM herring testes DNA (Sigma-Aldrich). These different combinations of target protein and chaperone were combined with various concentrations (as noted in figure captions) of magnesium chloride, calcium chloride, manganese chloride, scandium chloride, or potassium chloride and heated on a thermomixer (Eppendorf Thermomixer C) at the noted temperature for 15 min.

After heating, 10% of the total (T) protein solution was taken for an internal protein concentration reference. The remaining protein solution was then spun at 16.1k * g for 15 min in a centrifuge (Thermo Fisher accuSpin Micro 17R). The supernatant (S) fraction was drained and pipetted off, and the pellet (P) was resolubilized in 10X SDS. Equal portions of the total, supernatant, and pellet fractions were combined with 25 µL 1X SDS and 15 µL 4X loading buffer (Bioworld 21420018). 10 µL of the previous mixture was loaded into a 12% SDS polyacrylamide gel and run at 250 V for 30 minutes. Gels were stained and then covered with Fairbanks A, boiled for 30 seconds in a microwave, and allowed to stain for 5 minutes. Fairbanks A was drained off and replaced with Fairbanks D. (*4*) This was then boiled for 30 seconds in a microwave and allowed to destain overnight.

#### Circular Dichroism (CD)

400 µM Seq576 was annealed (heat to 95 °C for 2 minutes, cool down to 25 °C at 1 °C per minute) in buffer (10 mM Tris HCl pH 7.5, 1 mM KCl). Seq576 was then diluted to 1 µM in 10 mM Tris HCl, 1 mM KCl, pH 7.5 and either 0, 0.5, or 1 mM magnesium chloride. Samples were analyzed on a Jasco-1100 CD specrometer at 25 °C on temperature interval scan measurement mode at DIT 8 seconds, bandwidth 1 nm data pitch 0.1 nm, scanning speed 50 nm/minute.

#### Native Polyacrylamide Gel Electrophoresis

400 µM Seq576 was annealed (heat to 95 °C for 2 minutes, cool down to 25 °C at 1 °C per minute) in buffer (10 mM Tris HCl pH 7.5, 1 mM KCl). Seq576 was then diluted to 1 µM in 1X Blue Juice, with or without 3 mM magnesium chloride, and buffer. The sample

is then placed into a gel (Novex 20% TBE Gels) in 1X TB buffer with or without an additional 3 mM magnesium chloride. Gels were then stained with 1X Sybr Gold for 20 minutes and then visualized on a Gel Imager.

#### Chemical Aggregation Spin Down Assay

100 µM Luciferase was denatured in freshly made 3 M guanidinium chloride, 40 mM HEPES, pH 7.5 with KOH, overnight at 4 °C. The protein was diluted to 1 µM in the presence of either buffer alone (10 mM Tris HCl pH 7.5, 1 mM KCl), buffer and chaperone, or buffer and chaperone with different concentrations of magnesium chloride. Luciferase was left to aggregate for 3 minutes on the benchtop.

After aggregation, 10% of the total (T) protein solution was taken for an internal protein concentration reference. The remaining protein solution was then spun at 16.1k * g for 15 min in a centrifuge (Thermo Fisher accuSpin Micro 17R). The supernatant (S) fraction was drained and pipetted off, and the pellet (P) was resolubilized in 10X SDS. Equal portions of the total, supernatant, and pellet fractions were combined with 25 µL 1X SDS and 15 µL 4X loading buffer (Bioworld 21420018). 10 µL of the previous mixture was loaded into a 12% SDS polyacrylamide gel and run at 250 V for 30 minutes. Gels were stained and then covered with Fairbanks A, boiled for 30 seconds in a microwave, and allowed to stain for 5 minutes. Fairbanks A was drained off and replaced with Fairbanks D. This was then boiled for 30 seconds in a microwave and allowed to destain overnight.

#### Light Scattering Aggregation Assay

50 mM MOPS, 50 mM KCl, pH 7.5 with KOH, with or without 400 µM magnesium chloride was made to a final volume of 1.6 mL in a 2 mL quartz cuvette (MSE Supplies). For the cell crowding experiments, the buffer was supplemented with 200 g/L PEG4000. For physiological conditions, the MOPS was increased to 160 mM, and the KCl was increased to 120 mM. The cuvette was placed in a Cary Eclipse Fluorescence Spectrophotometer and measured at 360 excitation/emission, slit size 2.5/32.5 nm for 20 min at 41 °C. At the 30-second mark, luciferase was added to a final concentration of 140 nM.

### TagRFP675 Refolding Assay

TagRFP576 is expressed and purified as previously described *(24)*. TagRFP576 is diluted to 20 µM in 6 M guanidinium chloride, 40 mM HEPES, pH 7.5 with KOH in a glass vial. This solution is allowed to denature the protein overnight (18 hours) at room temp wrapped in foil.

A solution of 1 mM KCl and 10 mM Tris-HCl (pH 7.5) was prepared and placed inside a 2 mL cuvette with a stir bar. This solution was then supplemented with 1 µM and/or a noted concentration of salt. The solution was blanked and ran on a kinetic run with the settings of excitation 598 nm, emission 676 nm, high voltage, and both slits set to 5 nM and allowed to run for 3 minutes. At the 1-minute mark, denatured protein was added to the cuvette while the stir bar is spinning to a final concentration of 0.5 µM.

### α–Synuclein Purification

The $His_6$-SUMO-αS was chemically transformed into *Escherichia coli* BL21(DE3) cells. The cells were grown in LB Broth containing ampicillin (1 mM), incubated at 37 °C, and shaking at 200 rpm until the $OD_{600}$ reached a value of 0.8. We then induced protein expression using isopropyl β-d-thiogalactoside (IPTG) to a final concentration of 1 mM and the induced cells were incubated at 25 °C while shaking at 200 rpm overnight. The cells were harvested by centrifugation (8000 × *g* at 4 °C for 10 min), resuspended in lysis buffer (30 mM Tris pH 8.0, 500 mM NaCl), and were lysed using a cell disruptor (Branson Scientific sold by VWR, Radnor PA). The cell lysate was centrifuged (7000 × *g* for 15 min at 4 °C) and the supernatant was retained, while the cell debris was discarded. The supernatant was loaded on a column containing Profinity™ IMAC Ni-charged resin (Bio-Rad, Hercules, CA). The column was washed with wash buffer (20 mM Tris pH 8.0, 500 mM NaCl) and the pure SUMO-tagged α-synuclein was eluted with increasing concentrations of imidazole (50, 100, 150, 250 mM). The purified $His_6$-SUMO-αS protein was dialyzed with ULP1 into Tris-NaCl buffer (20 mM Tris pH 8.0, 500 mM NaCl) using 10 MWCO SnakeSkin dialysis tubing (ThermoFisher Scientific, Waltham, MA) and gently stirred overnight at 4°C. Cleavage of the $His_6$-SUMO tag from αS was confirmed via SDS-PAGE. Subsequently, the protein was buffer exchanged into Milli-Q water using Amicon Ultra 3 kDa centrifuge filters (Millipore Sigma, Burlington,

MA). The concentration of pure αS was determined using Nanodrop One (ε280 = 5960 M–1 cm–1), lyophilized, and stored at −80 °C until needed.

#### Cell Culture

The HEK-A53T$_{YFP}$ cells were cultured in DMEM (Gibco sold by ThermoFisher Scientific, Grand Island, NY) with 10% FBS (Neuromics, Edina, MN), Normocin (Invivogen sold by Fisher Scientific, Pittsburgh, PA; 1:500 dilution), and grown in an incubator at 37 °C and 5% $CO_2$.

#### In vivo aggregation of αS

HEK-A53T$_{YFP}$ cells were plated at a cell density of $1.5 \text{ x } 10^6$/mL in a PDL-treated 24-well plate (MatTek, Ashland, MA) and incubated for 24 hr at 37 °C, 5% $CO_2$. After 24 hr, the cells were transfected with α-synuclein preformed fibrils (PFFs) using the Lipofectamine 3000(ThermoFisher Scientific, Carlsbad, CA) protocol, which has been previously described (*25*), in OptiMEM (Gibco sold by ThermoFisher Scientific, Grand Island, NY) at a final concentration of 1 μM, where the cells were incubated for an additional 24 hr. The next day, the transfection media was replaced with cell culture media with and without divalent metals ($Mg^{2+}$, $Ca^{2+}$, $K^+$) for 24 and 48 hr prior to imaging. The conditions containing the divalent metals were prepared by dissolving $MgSO_4$, $CaCl_2$, and KCl in the cell culture media at concentrations of 2mM, 2mM, and 8mM, respectively. Subsequently, cells were stained with Hoechst 33342 (Cayman Chemical Company, Ann Arbor, MI) and images were taken at 24 and 48 hr using an Olympus Fluoview FV3000/2-photon confocal microscope.

#### ThT Fluorescence Assay

The aggregation of α-synuclein was monitored using ThT, which were performed similar to a previously described protocol *(17,18).* First, four samples were prepared containing α-synuclein (70 μM), which was dissolved in Tris buffer (20mM Tris, pH 7.4). Three of the samples were individually supplemented with 2mM $MgSO_4$, 2mM CaCl, and 8mM KCl. The samples were aggregated using a Thermomixer R (Eppendorf, Hamburg,

Germany) at 37 °C, while constantly shaking at 1000 rpm. Time points were taken every 24 hr on a Tecan Infinite M Plex microplate reader (Tecan, Grödig, Austria) using 5 μL of each sample, 5 μL ThT (20μM), and 95 μL Tris buffer. The ThT values are reported as averages of each point in triplicate, where the error bars are represented as standard deviation.

### Supplemental Figures

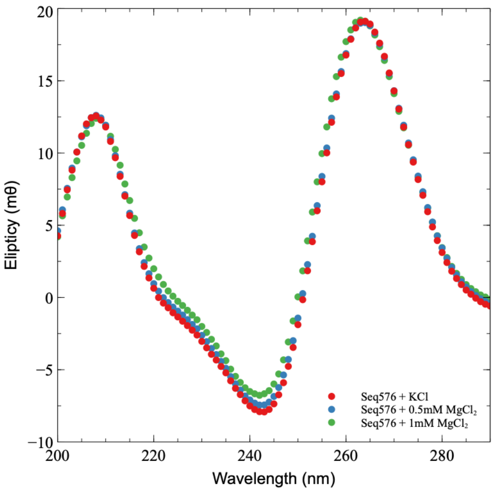


Supplemental Figure S1: Circular Dichroism spectrum of Seq576 with and without magnesium chloride

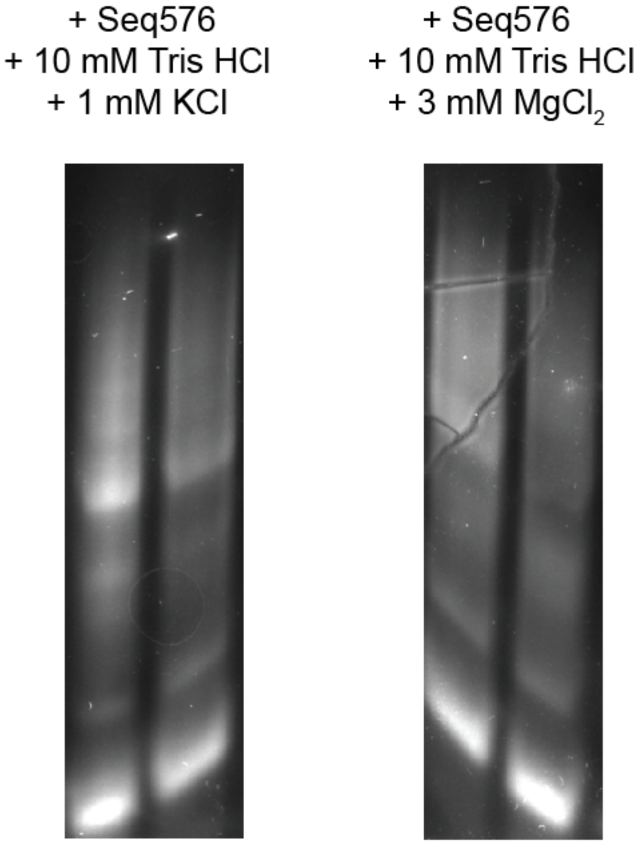


Supplemental Figure S2: Native PAGE of Seq576 with and without magnesium chloride, stained with Syber Gold

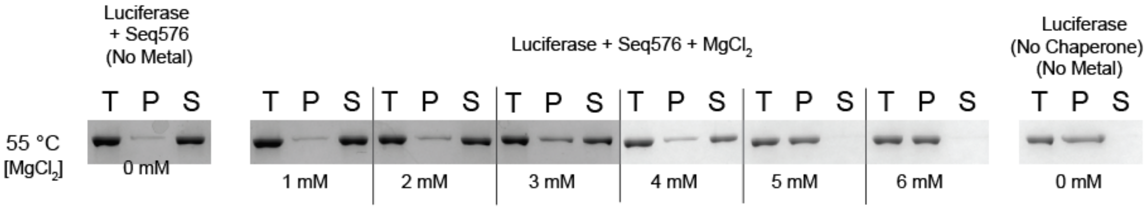


Supplemental Figure S3: Heat aggregation of luciferase with Seq576 in the or the presence or absence of magnesium chloride in sodium phosphate.

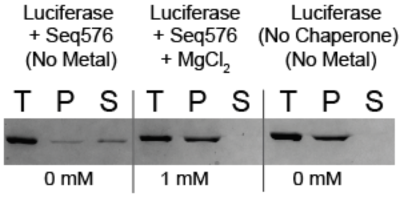


Supplemental Figure S4: Chemical aggregation of luciferase with Seq576 in the presence or absence of magnesium chloride

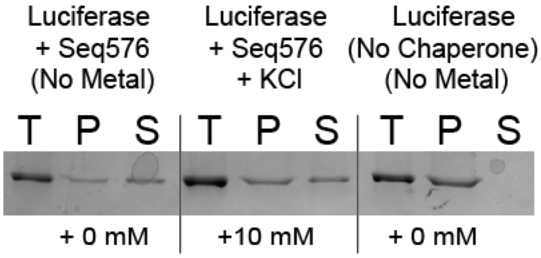


Supplemental Figure S5: Chemical aggregation of luciferase with Seq576 in the presence or absence of additional potassium chloride

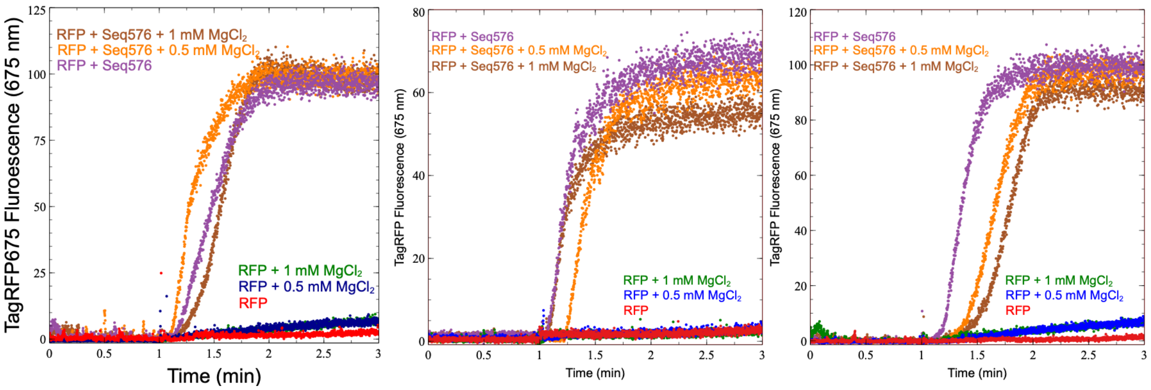


Supplemental Figure S6: TagRFP576 native wavelength fluorescent refolding assay in the presence or absence of Seq576 and magnesium chloride.

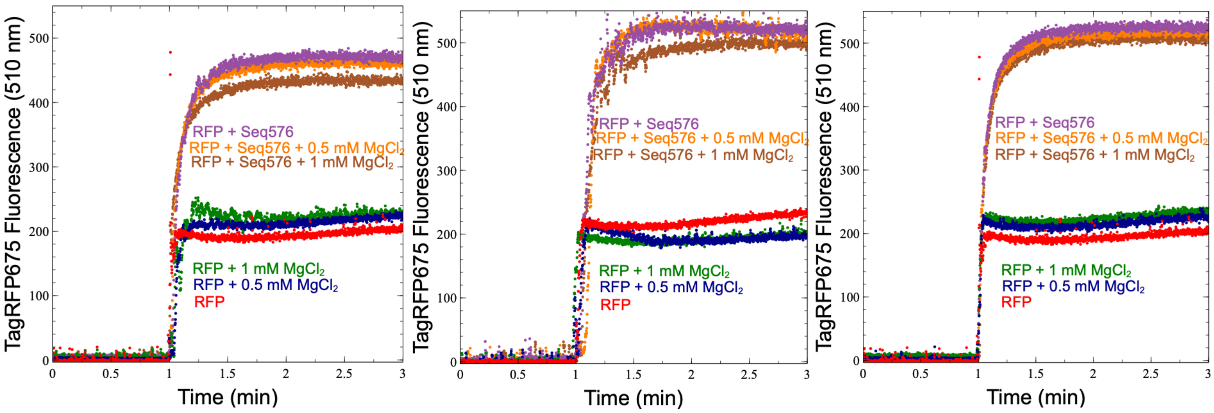


Supplemental Figure S7: TagRFP576 intermediate wavelength fluorescent refolding assay in the presence or absence of Seq576 and magnesium chloride.

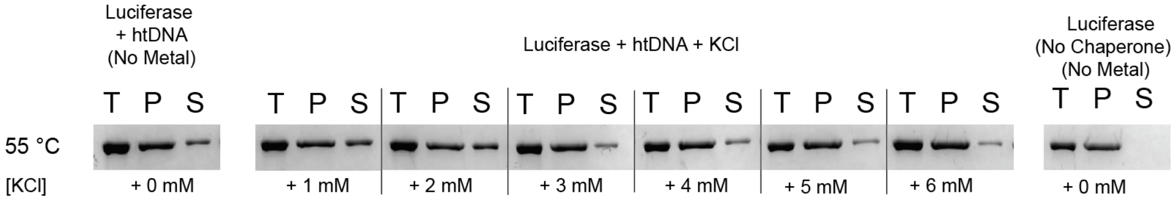


Supplemental Figure S8: Heat aggregation of luciferase with htDNA in the presence or absence of additional potassium chloride.

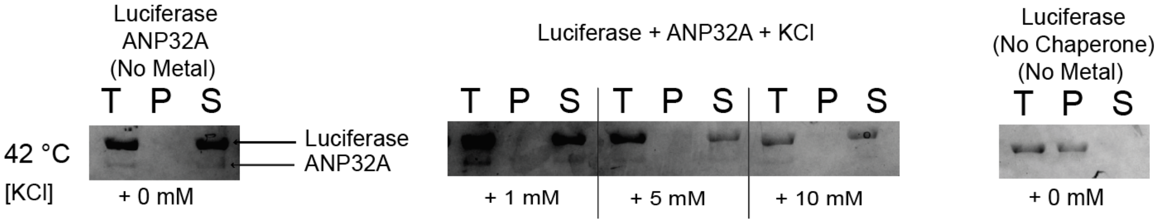



Supplemental Figure S9: Heat aggregation of luciferase rescued with ANP32A in the presence or absence of additional potassium chloride.

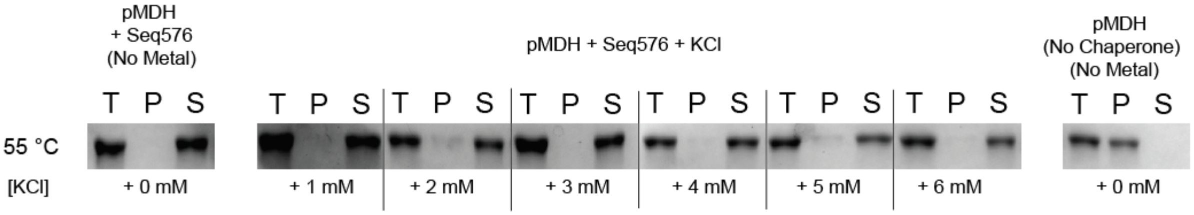



Supplemental Figure S10: Heat Aggregation of MDH rescued with Seq756 in the presence or absence of additional potassium chloride.

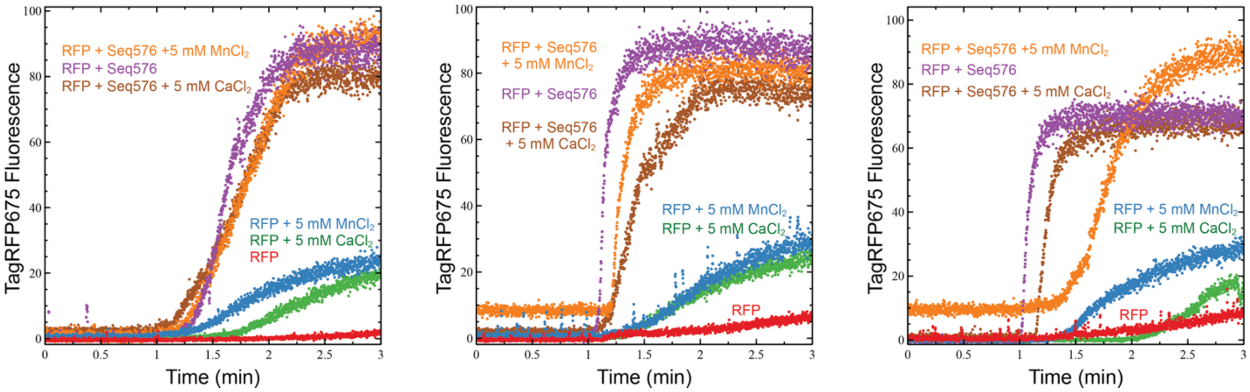



Supplemental Figure S11: TagRFP576 native wavelength fluorescent refolding assay in the presence or absence of Seq576 and manganese chloride and calcium chloride.

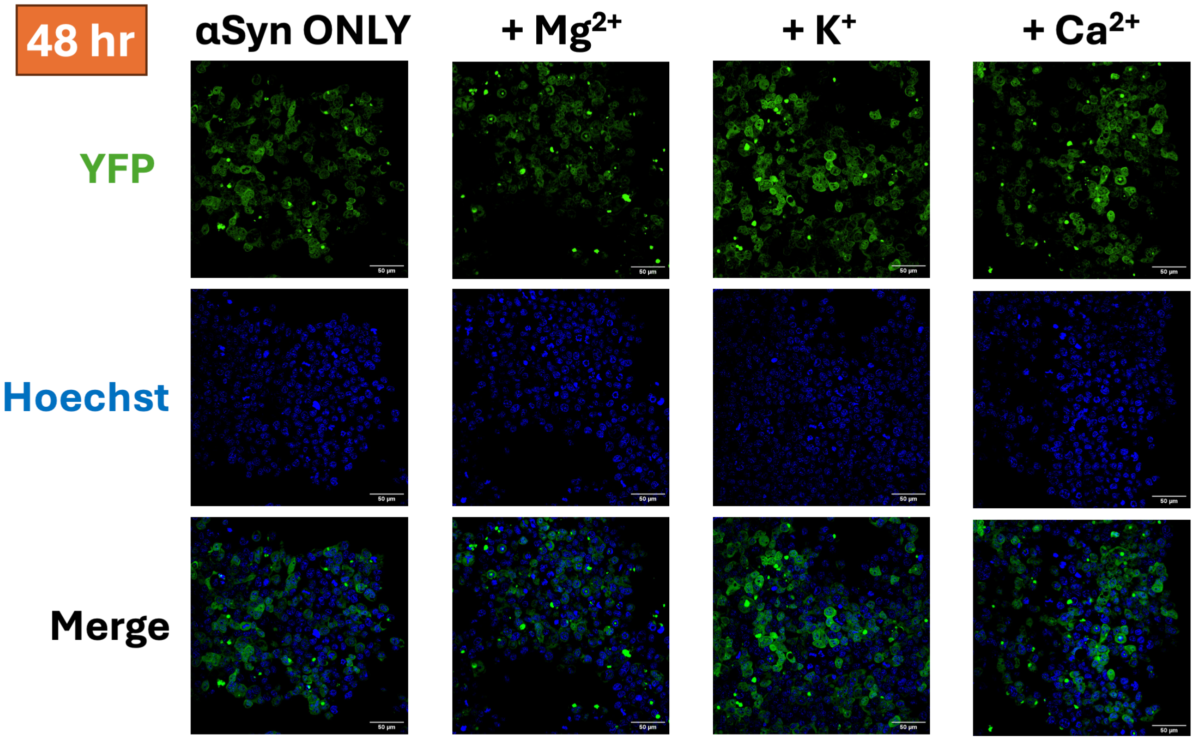


48 hr
αSyn ONLY
+ $Mg^{2+}$
+ $K^{+}$
+ $Ca^{2+}$
YFP
Hoechst
Merge
50 µm


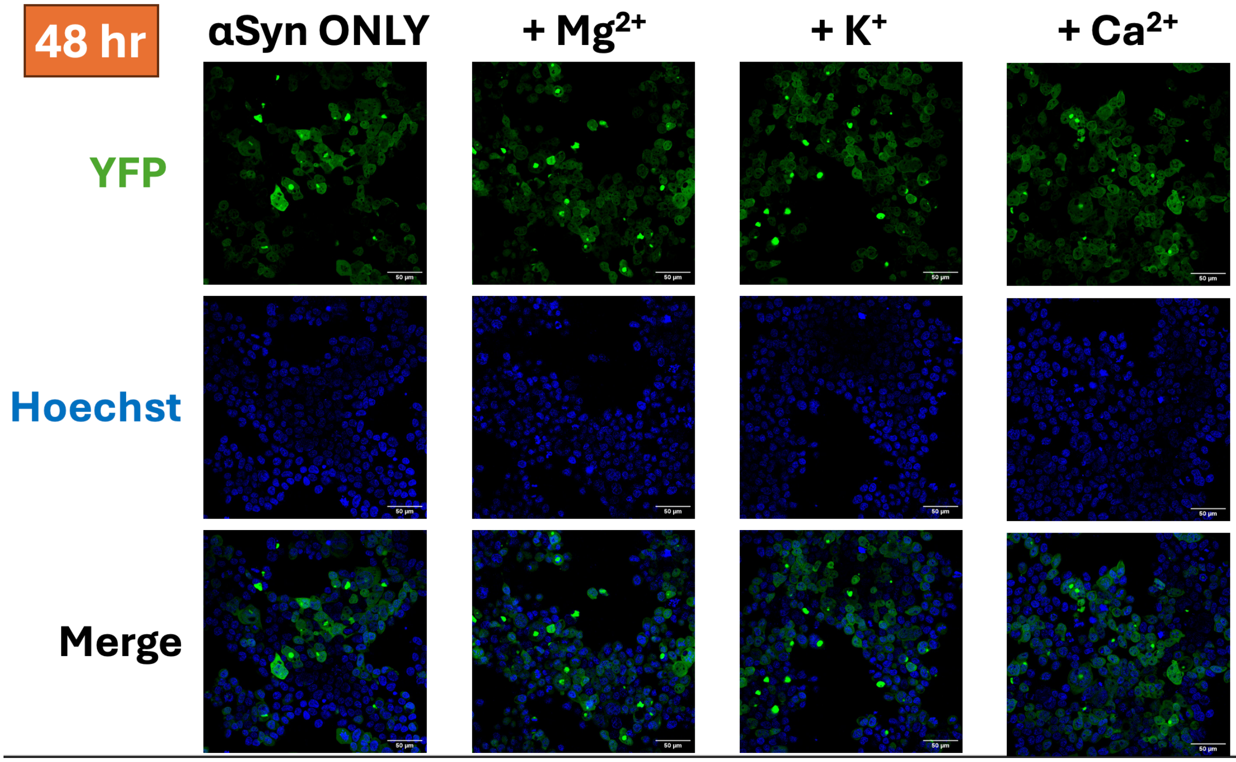


48 hr
αSyn ONLY
+ $Mg^{2+}$
+ $K^{+}$
+ $Ca^{2+}$
YFP
Hoechst
Merge
50 µm

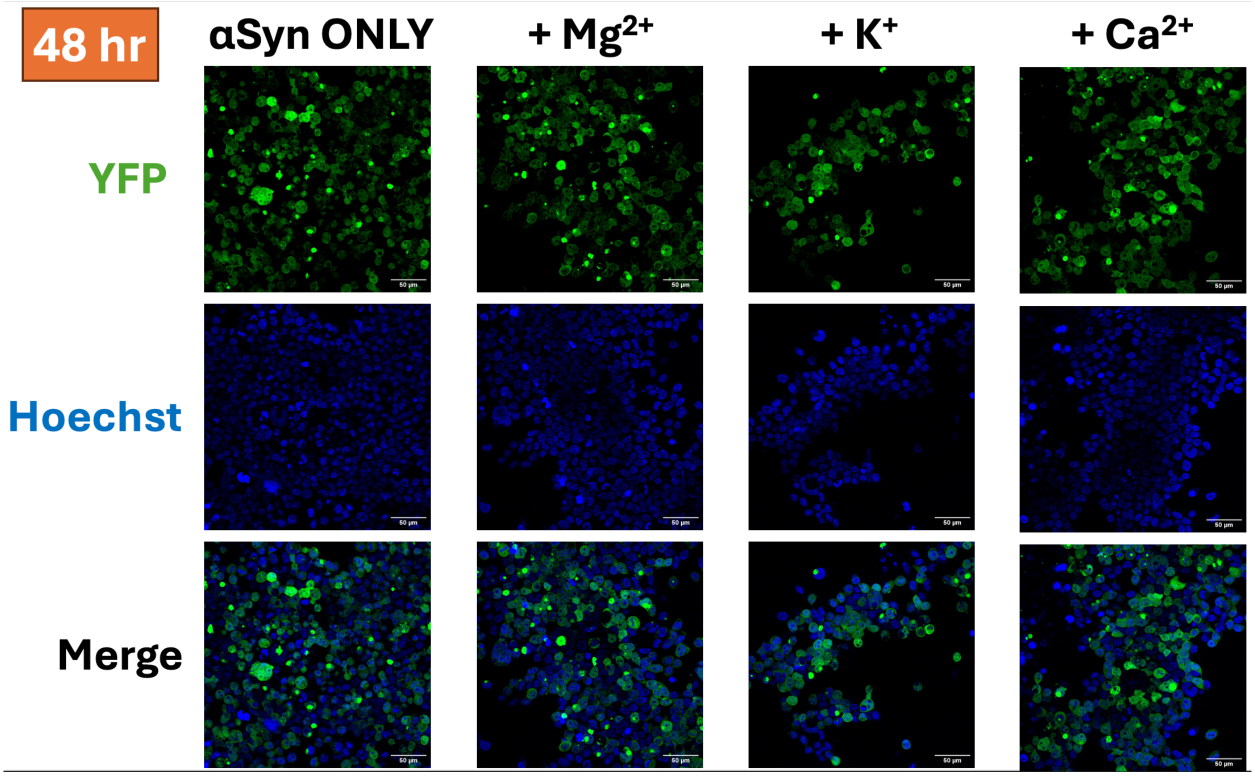


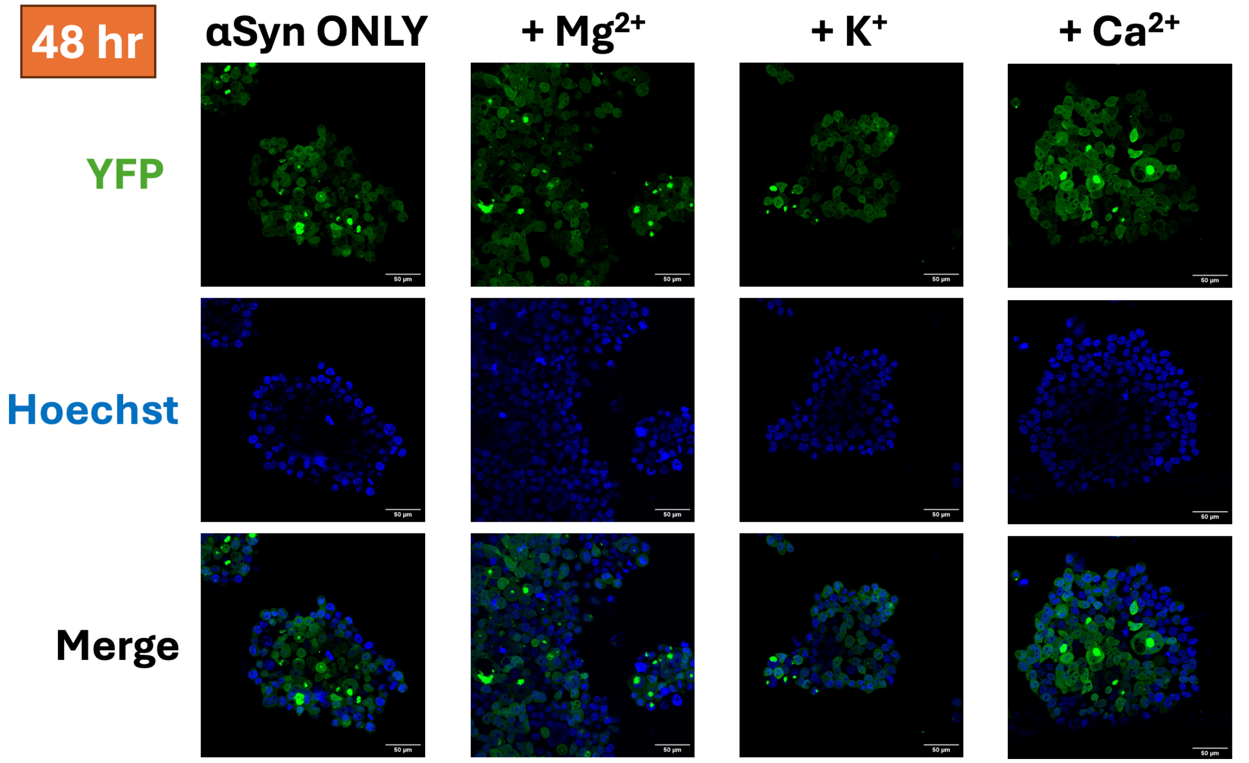


Supplemental Figure 12: Four trials of HEK cell α-synuclein after 48 hours of salt media change used for quantification.

**Table S1.** Normalized Misono softness

| | **Softness ($Y^{\dagger}$)** |
| --- | --- |
| $Mn^{2+}$ | 0.80 |
| $Zn^{2+}$ | 0.68 |
| $Mg^{2+}$ | 0.59 |
| $Sc^{3+}$ | 0.49 |
| $Ca^{2+}$ | 0.43 |

† Adjustments have been made for $Mg^{2+}$ and $Sc^{3+}$. The third electron of $Mg^{2+}$ and the $4^{th}$ electron of $Sc^{3+}$ are hard to remove. The ions are quite small and have high surface charge density that allows for significant polarization of ligands. They also have high desolvation energies. As a result, Misono’s reliance on ionization energies and atomic radii over-penalize some ions in terms of the softness calculation.

**TABLE S2.** Timeline of the protein biochemistry course-based undergraduate research experience (CURE)

| Description | Time | Notes |
| --- | --- | --- |
| **Week 1 – Introduction and bacterial transformation** | | |
| Lecture: introduction to the CURE, protein folding, enzymatic activity, and chaperones | Day 1 | Introduce research questions and the recombinant MDH1 expression system. |
| Transformation of competent *E. coli* BL21(DE3) | Day 2 | Introduce the human MDH1 (hMDH) expression plasmid by heat shock. |
| **Week 2 – Recombinant protein expression and purification** | | |
| Protein expression and plasmid miniprep | Day 1 | Prepare cultures and induce recombinant protein expression with IPTG. |
| Cell lysis, nickel-affinity purification, and dialysis | Day 2 | Isolate and prepare His-tagged hMDH for biochemical experiments. |

| Description | Time | Notes |
| --- | --- | --- |
| **Week 3 – Functional characterization of purified MDH1** | | |
| Enzyme activity and kinetic measurements | Lab | Monitor NADH consumption at 340 nm to assess catalytic activity. |
| Analysis of initial velocities and kinetic parameters | Lab/ post-lab | Construct Michaelis–Menten plots and estimate $K_m$ and $V_{max}$. |
| **Week 4 – Repetition and optimization of enzyme kinetics** | | |
| Repeat kinetic measurements and compare results | Lab | Evaluate reproducibility, optimize assay conditions, and assess functional integrity. |
| **Week 5 – Introduction to protein aggregation assays** | | |
| Thermal aggregation and sedimentation (spin-down) assays | Lab | Compare hMDH alone and with Seq576, $MgCl_2$, or both. |
| SDS-PAGE and analysis of pellet and supernatant fractions | Lab/ post-lab | Visualize protein distribution and estimate the relative insoluble fraction. |
| **Subsequent weeks – Investigation of protein stability and aggregation** | | |
| Repeat thermal aggregation assays; refine experimental conditions | Lab | Assess reproducibility and temperature-dependent aggregation. |
| Room-temperature aggregation experiments | Lab | Investigate aggregation in the absence of thermal stress. |
| Enzyme activity under different experimental conditions | Lab | Examine the influence of magnesium, chaperones, and thermal stress on retained activity. |
| **Final stage – Data analysis and scientific communication** | | |
| Compile results, prepare figures, and interpret findings | Lab/ post-lab | Compare group data and relate results to protein stability and chaperone activity. |
